# Haplotype-resolved expression provides a cis-specific benchmark for sequence-to-function models

**DOI:** 10.64898/2026.11.27.769793

**Authors:** Zhuoran Xu, Chenxi He, Yuan Zhang, Rundong Hua, Kai Wang

## Abstract

Current evaluations of sequence-to-function (S2F) models such as Enformer, Borzoi and AlphaGenome conflate cis-regulatory effects with trans-acting and environmental variation, underestimating their ability to predict personalized regulatory effects. We introduce a haplotype-contrast evaluation framework to isolate cis-regulatory effects, revealing substantially better performance of existing S2F models without fine-tuning across GTEx and MAGE data. We conclude that haplotype-resolved expression provides a more direct benchmark for regulatory variant effect prediction.

## Main

Sequence-to-function (S2F) models such as Enformer, Borzoi, and AlphaGenome aim to learn the regulatory grammar encoded in DNA sequence to predict gene expression and other molecular profiles, enabling in silico prediction of variant effects [1, 2, 3]. Although these models have demonstrated strong performance in cross-gene expression prediction, where training on reference genomic sequences associated with a subset of genes allows generalization to unseen genes, they remain limited in personalized expression prediction [4, 5]. Recent studies have sought to address this limitation by exposing models to genetic variation across individuals during training [6, 7, 8, 9]. However, these limitations may also partly reflect how model performance is evaluated. These existing evaluation studies have averaged predicted expression over each individual’s two haplotypes, which we denote as haplotype expression means, and correlated these predictions with measured gene expression across individuals [4,5]. Such comparisons conflate cis-regulatory effects with trans-acting and environmental variation that cannot be inferred from local DNA sequence. For example, Spiro et al. reported median Pearson correlations of experimental and predicted expression of <0.05 for Enformer [8] and concluded that personal-genome models still have difficulty learning generalizable cis-regulatory grammar. Here we hypothesize that poor personalized-expression prediction does not necessarily imply poor prediction of cis-regulatory effects by S2F models, as conventional evaluations may underestimate these capabilities.

Gene expression from each haplotype reflects the combined contributions of cis-regulatory effects, a shared individual baseline arising from trans-acting and environmental influences, and measurement noise (Fig. 1a). Conventional evaluations based on haplotype expression means may therefore obscure model performance by conflating cis-regulatory effects with between-individual variation in the baseline expression. Here we introduce a haplotype-contrast evaluation framework that cancels the shared baseline using the log expression ratio between the two haplotypes within an individual, where contrast-based measurements have also been shown to improve learning of cis-regulatory effects during model training [10]. Under our variance model, the cis signal-to-noise ratio (SNR) increases from 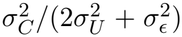 for haplotype expression means to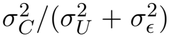 for single-haplotype expression and is highest for haplotype expression contrasts, at 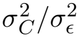, eliminating the shared baseline contribution of 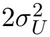 in mean-based evaluation (see Methods). Furthermore, as haplotype measurement uncertainty can be quantified using long-read transcriptome sequencing data [11], we expect the advantage of cis-specific evaluation to be stronger for genes with high-quality haplotype measurements.

**Figure 1:**
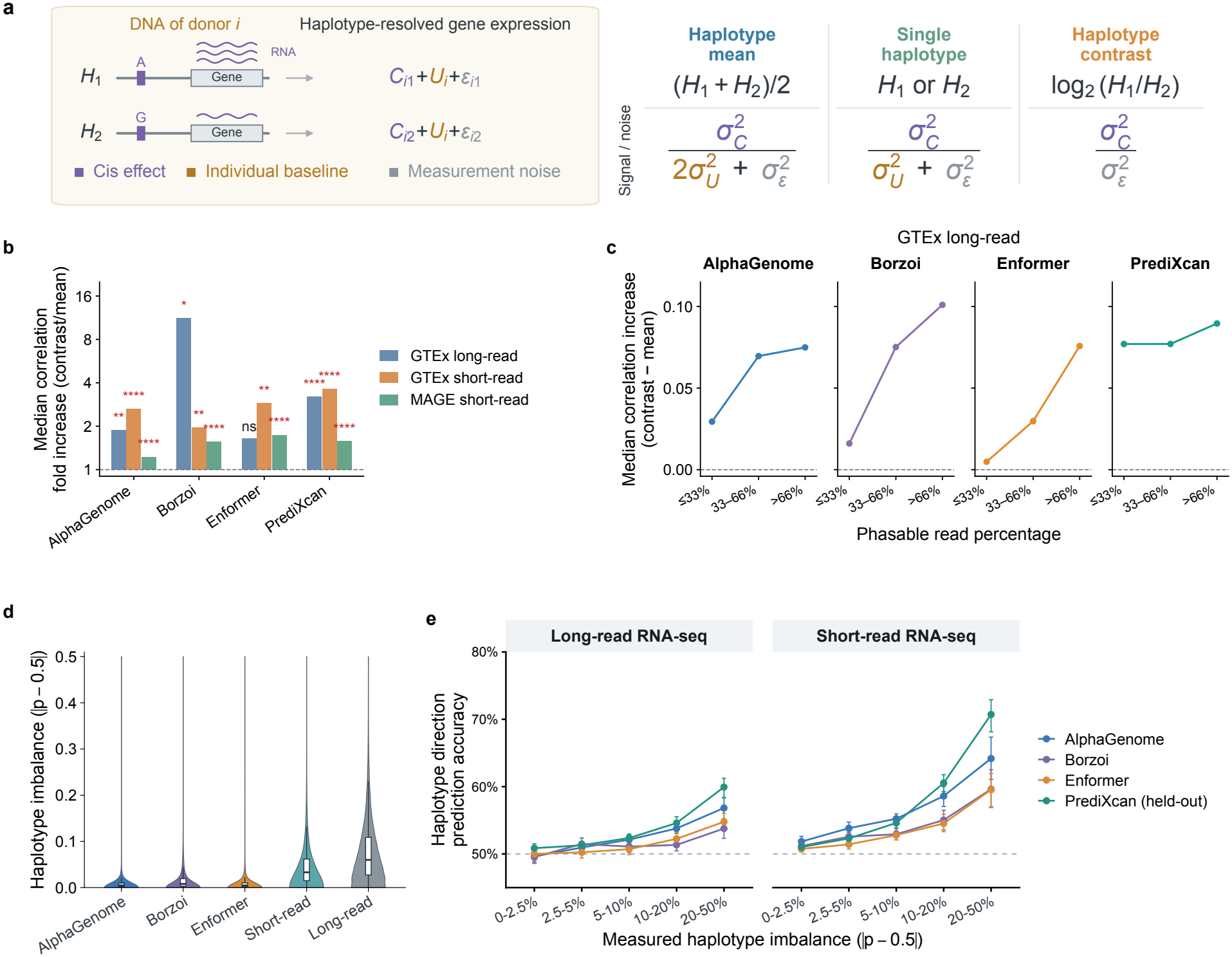
Haplotype expression contrasts reveal predictive capabilities and limitations of existing models. (a) Schematic showing how haplotype expression contrasts remove shared individual influences to increase the cis signal-to-noise ratio. (b) Fold increases in median gene-wise Pearson correlation for contrasts relative to means in GTEx long-read (LR), GTEx short-read (SR) and MAGE SR data. Ratios of medians are shown on a logarithmic axis. (c) Differences in median correlation between contrasts and means in GTEx LR data, stratified by phasable read percentage, the percentage of reads assigned to a haplotype. (d) Predicted and measured haplotype imbalance in GTEx, defined as |*p −* 0.5|, where *p* is one haplotype’s expression proportion. Boxes show medians, interquartile ranges and 1.5-IQR whiskers. (e) Accuracy in predicting which haplotype has higher expression, stratified by measured imbalance. Error bars indicate 95% donor-bootstrap confidence intervals; the dashed line marks 50% accuracy. Stars in b indicate exploratory two-sided gene-paired *t*-tests comparing contrast-based and mean-based correlations, with Benjamini–Hochberg correction across 12 comparisons: * adjusted *P <* 0.05, ** *P <* 0.01, *** *P <* 0.001, **** *P <* 0.0001; ns, not significant.

To examine whether haplotype expression contrasts better reflect model performance than expression means, we compared these two measurements using Pearson correlations between predicted and measured gene expression for the S2F models AlphaGenome, Borzoi and Enformer, and the linear model PrediXcan [12]. We used phased genomes and haplotype-resolved RNA-seq measurements from GTEx [13, 14], comprising 2,702 genes from 37 individuals with both long-read and short-read measurements, and MAGE [15], comprising 1,489 genes from 200 individuals with short-read measurements.

Consistent with our variance model, median correlations across all four models were higher for haplotype expression contrasts than for haplotype expression means, whose low correlations were also reported in previous research [8] (Fig. 1a–c). In GTEx long-read data, performance gains were more pronounced at higher phasable fractions (that is, fraction of reads that are phasable), where allelic imbalance measurements were more confident. Among genes with phasable fractions above 66%, switching from haplotype expression means to haplotype expression contrasts increased AlphaGenome’s median correlation from 0.083 to 0.158 (Fig. 1c). Similar results were also observed using short-read measurements, where AlphaGenome’s median correlation increased 2.6-fold (0.054 to 0.143) in GTEx and 1.2-fold (0.083 to 0.101) in MAGE, without any model fine-tuning (Fig. 1b). Consistent trends were observed for Borzoi, Enformer, and PrediXcan. This smaller gain in MAGE may reflect reduced variation in shared trans-acting and environmental influences in cultured lymphoblastoid cell lines in MAGE compared with heterogeneous tissues in GTEx, leaving less non-cis variation for haplotype expression contrasts to eliminate.

We further examined model performance in predicting the magnitude and direction of haplotype expression differences (Fig. 1d,e). In GTEx, median haplotype imbalance, defined as the absolute deviation of the haplotype expression proportion from 0.5, was 0.033 for short-read and 0.060 for long-read measurements. The imbalance magnitudes predicted by all three S2F models were substantially smaller than those measured (approximately 4–13-fold), with median values ranging from 0.005 to 0.008 (Fig. 1d). A similar pattern was observed in MAGE, where median measured haplotype imbalance was 0.049, compared with 0.004–0.006 across the three S2F models (approximately 8–14-fold) (Supplementary Fig. S1a), consistent with previous reports of underestimated regulatory effects [16,17]. In addition, as measured haplotype imbalance increased, models were more likely to correctly predict which haplotype had higher expression, although accuracy remained limited even in the highest imbalance group in both cohorts (GTEx: 53.8–56.8% for long-read and 59.5–64.2% for short-read measurements; MAGE: 58.6–62.1%; Fig. 1e and Supplementary Fig. S1b).

To better understand the S2F models’ ability to capture cis-regulatory effects, we focused on genes carrying high-confidence fine-mapped eQTL variants, hereafter termed “target variants”, with substantial measured haplotype imbalance in the direction supported by eQTL effects (Fig. 2a). In GTEx, all three S2F models predicted regulatory direction more accurately and produced larger haplotype imbalance magnitudes when target variants were located within 20 kb of the transcription start site (accuracy: 61.2–71.4%; median imbalance: 0.009–0.011) than farther away (50.0–56.2% and 0.004–0.006, respectively; Fig. 2b). In contrast, measured imbalance magnitudes were similar between proximal and distal groups, and the linear model PrediXcan maintained comparable direction prediction accuracy (81.6% and 80.2%, respectively). Similarly, in MAGE lymphoblastoid cell lines, distal direction accuracy was also lower for Borzoi and Enformer (57.0% and 53.1%), whereas AlphaGenome showed a smaller decrease from 68.2% to 65.1% (Fig. 2e). These results indicate weaker capture of distal regulatory effects by S2F models, consistent with previous findings [18], with the extent of this limitation varying across models and cohorts.

**Figure 2:**
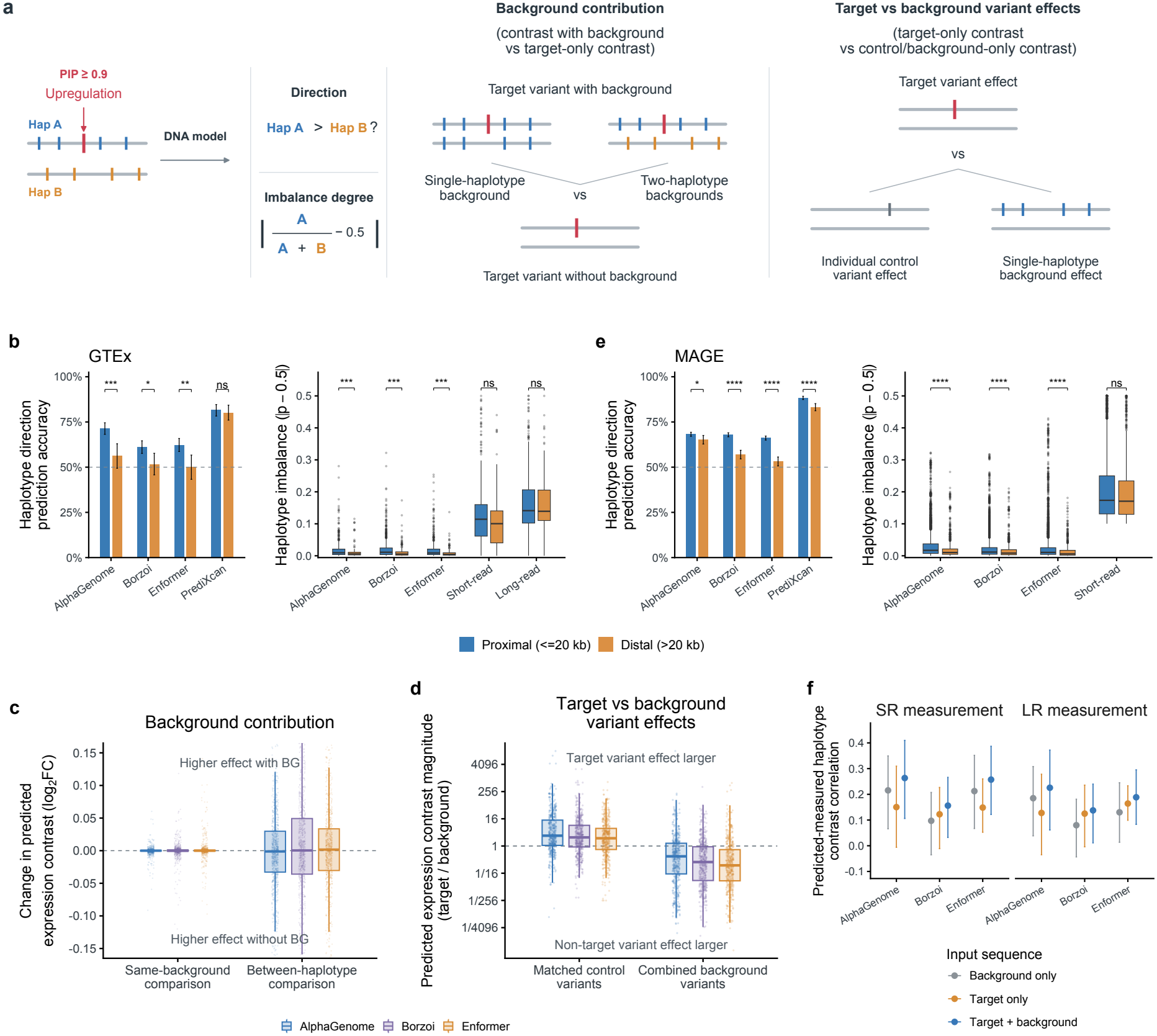
Haplotype expression contrasts help characterize limitations in variant effect prediction. (a) Sequence comparisons used to examine target and background variant effects. (b,e) Accuracy in predicting which haplotype has higher expression (left) and predicted and measured haplotype imbalance (right) in GTEx (b) and MAGE (e). Variants are grouped by distance from the transcription start site: proximal (*≤* 20 kb) or distal (*>* 20 kb). (c) Changes in predicted expression contrasts relative to target-only predictions, using the same background for both sequences (left) or distinct personal haplotype backgrounds (right). (d) Ratios of predicted target effect magnitudes to those of individual matched controls (left; median across controls) or combined background variants on the target-bearing haplotype (right). Effects are measured as absolute expression log_2_ fold changes. (f) Pearson correlations between predicted and measured haplotype expression contrasts for target-only, background-only and full personal sequences. Boxes show medians, interquartile ranges and 1.5-IQR whiskers. Error bars indicate 95% confidence intervals from donor-bootstrap resampling (b,e) or paired gene-bootstrap resampling (f). Stars indicate two-sided bootstrap comparisons with Benjamini–Hochberg correction within b and e: * adjusted *P <* 0.05, ** *P <* 0.01, *** *P <* 0.001, **** *P <* 0.0001; ns, not significant.

We next examined whether personal genetic background altered predicted target variant effects in GTEx, as previous work has reported background-dependent variant effect predictions [19]. As shown in Fig. 2a,c, predicted target variant effects were relatively stable when the two sequences shared the same background sequence (median absolute change: 0.0007–0.0010 log_2_ units), while the distinct variant sets on the two personal haplotypes shifted predicted expression contrasts roughly 40-fold more.

To examine whether models can distinguish functional regulatory variants from background variants, we compared their predicted effect magnitudes with matched control variants. Here we select control variants from heterozygous SNVs in the same individual outside the relevant fine-mapped credible sets, matching for allele frequency, TSS distance and upstream/downstream location. Target variants had larger predicted effect magnitudes than individual matched controls (median target-to-control ratios: 2.2–2.9 across models), indicating some selectivity in variant effect prediction. However, the combined effects of background variants on the target-bearing haplotype exceeded the effect of the target variant alone in 70–79% of observations (Fig. 2a,d). In addition, predictions incorporating both target and background variants consistently achieved the highest correlations with measured haplotype expression contrasts, whereas neither target-only nor background-only predictions consistently outperformed the other across models and sequencing platforms (Fig. 2f). These results suggest that target and background variants may provide complementary predictive information, as background variants may also include functional variants regulating gene expression. Together, these findings demonstrate how haplotype-contrast evaluation can reveal cis-regulatory predictive capabilities and identify model limitations to guide future training.

## Data availability

GTEx v9 long-read RNA-seq data and paired phased whole-genome sequencing genotypes are available through the AnVIL GTEx v9 workspace under dbGaP accession phs000424.v9.p2 [14]. GTEx v8 phASER haplotype expression matrices and GTEx v10 fine-mapping results are available from the GTEx Portal [13, 20]. MAGE RNA-seq data are available at NCBI BioProject PRJNA851328. MAGE processed expression and QTL data are available from Zenodo and the MAGE repository [15]. Corresponding phased whole-genome sequencing genotypes are available from the 1000 Genomes Project high-coverage phased release of 28 October 2020.

## Code availability

Code for the analyses and figures is available at https://github.com/WGLab/HaplotypeExpression.

## Acknowledgements

We thank the GTEx donors and their families, the GTEx Consortium, and the MAGE investigators and study participants for making these data resources available. GTEx received funding from the NIH Office of the Director’s Common Fund and six NIH institutes: NCI, NHGRI, NHLBI, NIDA, NIMH and NINDS. This study is supported by NIH grant HG013359 and the CHOP Research Institute.

## Author contributions

Z.X. and K.W. conceived and designed the study. Z.X. developed the analytical framework, performed the analyses, prepared the figures, and drafted the manuscript. C.H., Y.Z., and R.H. contributed to the analyses and interpretation of the results. K.W. supervised the study. All authors revised the manuscript.

## Competing interests

The authors declare no competing interests.

## Online Methods

### Data cohorts

We included GTEx tissue samples with long-read (LR) RNA-seq from Glinos et al. [14], matched short-read (SR) RNA-seq haplotype counts from the GTEx v8 phASER resource [20], and GTEx v9 phased whole-genome sequencing data [13]. After excluding cell lines, technical replicate libraries and the contaminated donor GTEX-WY7C, the cohort comprised 52 tissue samples from 45 individuals across 13 tissues.

We also used MAGE SR RNA-seq data from lymphoblastoid cell lines with matched phased genomes from the 1000 Genomes Project [15]. We excluded HG00237 and NA11919 because of reported sample swaps and NA12878 because its GM12878 cell line was represented in the model prediction tracks. From the remaining 728 eligible donors, we randomly selected 200 individuals to limit computational cost and used one RNA-seq sample per individual.

### Haplotype-resolved expression quantification

Short-read haplotype counts were obtained from published phASER results for GTEx and generated using phASER for MAGE. Counts were oriented to the corresponding whole-genome sequencing (WGS) haplotypes, excluding observations with unresolved orientation.

Long reads were first assigned to genes and then to haplotypes within each gene. For reads overlapping multiple genes, we assigned each read to the gene whose transcript structure is covered most by the read. Reads without exonic overlap were excluded. Reads were assigned to haplotypes based on phased WGS. Bases supporting H1 and H2 were scored separately using weights derived from their Phred quality scores:

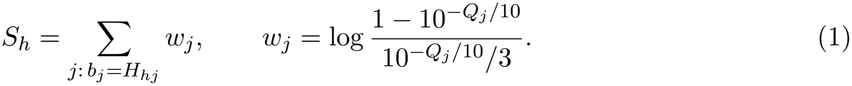

Here, *Q*_*j*_ is the Phred quality score of base *j*. Reads were assigned to the higher-scoring haplotype when

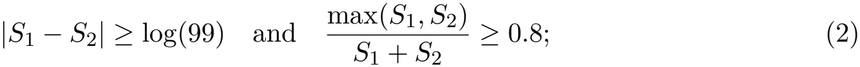

otherwise, they remained unassigned. Assigned reads were counted per gene and haplotype.

### Model configurations and prediction

AlphaGenome, Borzoi and Enformer were evaluated using pretrained weights without fine-tuning [1, 2, 3]. Each personal haplotype sequence was supplied separately, with input windows centred on the gene transcription start site (TSS). AlphaGenome used the all-fold checkpoint with 131,072-, 524,288- or 1,048,576-bp inputs, choosing the smallest window accommodating the gene span plus 16,384-bp flanks on each side. Borzoi used replicate-0 weights with 524,288-bp inputs, and Enformer used the official-rough checkpoint with 196,608-bp inputs. AlphaGenome predictions used forward sequences; Borzoi and Enformer predictions averaged forward and reverse-complement outputs.

Output tracks were matched to tissue type for GTEx data and to GM12878 for MAGE data. Related tissue tracks were used when exact matches were unavailable. AlphaGenome and Borzoi gene-expression predictions were obtained by summing RNA-seq coverage over annotated exon unions, after reversing Borzoi’s output transformations. Genes with exons outside the available prediction region were excluded. Enformer predictions summed CAGE signal over bins containing annotated transcript TSSs and their immediate flanking bins.

For MAGE data, we used published GTEx v8 lymphoblastoid-cell-line PrediXcan weights [12]. For GTEx data, we retrained PrediXcan models for all 13 tissues after excluding evaluation individuals from the training data, because the published models included these individuals. Models were trained using elastic-net regression on SNVs within 1 Mb of each gene’s TSS, with covariate-adjusted expression as the outcome and regularization selected by five-fold cross-validation. For both datasets, haplotype expression scores were calculated as linear combinations of effect-allele indicators weighted by the fitted coefficients and used without logarithmic transformation.

### Evaluation targets and correlation analysis

Evaluation targets derived from RNA measurements were calculated as haplotype expression means (*A*), single-haplotype expression (*H*_*k*_) and haplotype expression contrasts (*D*):

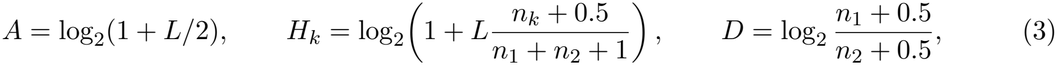

where *n*_1_, *n*_2_ denote haplotype-assigned read counts and *L* denotes total gene expression normalized to CPM, including reads without haplotype assignments. Evaluation required at least 20 haplotype-assigned reads per observation.

Predicted values were calculated from S2F outputs *p*_1_, *p*_2_ for the two haplotype sequences:

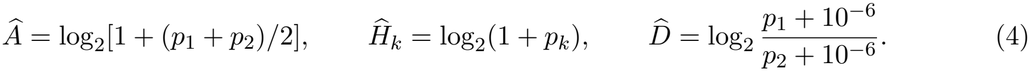

For PrediXcan haplotype scores *S*_1_, *S*_2_,

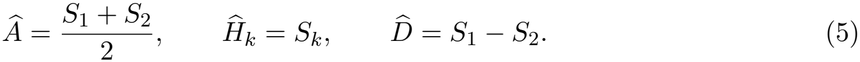

Single-haplotype evaluation used 500 random selections of one haplotype per donor, with each selection shared across genes, tissues, models and sequencing platforms.

Performance was assessed by gene-wise Pearson correlation between predicted and measured values for each evaluation target. For GTEx, we first removed tissue means separately from predictions and measurements:

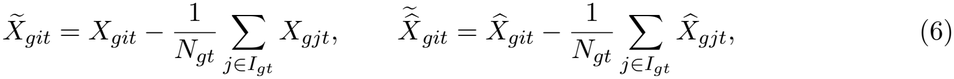

where *X* denotes *A, H*_*k*_ or *D, g* denotes the gene, *i* the individual and *t* the tissue. *I*_*gt*_ is the set of individuals with paired predictions and measurements for gene *g* in tissue *t*, and *N*_*gt*_ =|*I*_*gt*_|. The correlation for each gene was then calculated across its eligible individual–tissue observations:

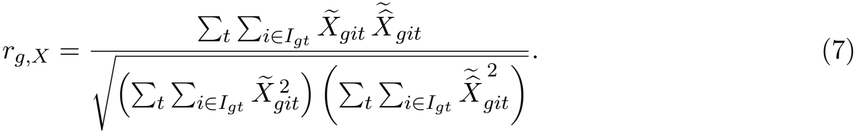

Thus, tissue-specific mean differences were removed without scaling variances or averaging tissue-specific correlations. MAGE contained one cell type, so correlations were calculated directly across individuals for each gene.

GTEx gene–tissue groups required at least two donors, and each gene required ∑_*t*_(*N*_*gt*_ − 1) ≥ 2. MAGE genes required at least 20 donors. All models and evaluation targets were compared using common observations and genes with defined correlations, including all single-haplotype draws. GTEx LR results were grouped by each gene’s median phasable fraction.

For GTEx, the intersection across all four models, both sequencing technologies and all three evaluation targets comprised 2,702 genes from 42 tissue samples spanning eight tissues and 37 individuals. For MAGE, short-read RNA sequencing of lymphoblastoid cell lines derived from 1000 Genomes Project individuals yielded a common evaluation set of 1,489 genes from 200 individuals.

### Signal-to-noise framework

To describe signal-to-noise ratios (SNRs), log haplotype expression at a fixed gene and tissue was decomposed as

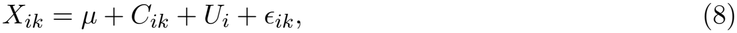

where *µ* is the gene–tissue baseline, *C*_*ik*_ the cis effect, *U*_*i*_ the shared individual effect and *ϵ*_*ik*_ measurement noise and unshared residual variation. Assuming mutually uncorrelated components, uncorrelated cis effects between haplotypes, and equal cis and residual variances for both haplotypes gives

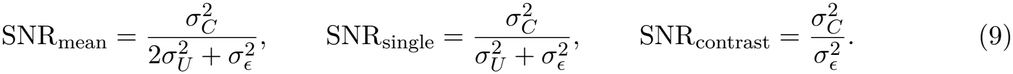

The mean uses a first-order approximation of log mean expression by mean log expression around balanced haplotypes; the log-ratio contrast cancels *U*_*i*_. These schematic SNRs were not estimated from observed correlations.

### Data analysis

For the analyses in Fig. 2, we retained genes for which RNA measurements and eQTL evidence agreed on which haplotype had higher expression. These genes carried high-confidence regulatory variants (fine-mapping PIP *≥* 0.9), hereafter termed target variants, and showed substantial measured haplotype imbalance (*≥* 0.1) in the direction supported by eQTL effects in at least one sequencing platform, yielding 967 gene–sample observations across 480 genes and 40 individuals in GTEx, and 8,061 observations across 465 genes and 200 individuals in MAGE (Fig. 2a). eQTL evidence came from tissue-matched GTEx v10 SuSiE results and published MAGE fine-mapping results. Phased WGS identified the haplotype carrying each target variant, and the eQTL effect indicated whether that haplotype should have higher or lower expression. When several target variants were present, they had to agree on this direction and fall within all three models’ input windows. Observations with unresolved genotypes were excluded. For distance comparisons, genes were classified as proximal if all targets were within 20 kb of the TSS and distal if all were farther away; those with both proximal and distal targets were excluded. Donor-bootstrap resampling was used to estimate confidence intervals for direction accuracy (2,000 resamples) and test proximal–distal differences in accuracy and median haplotype imbalance (20,000 resamples, centered at zero to construct the null distribution).

For background variant contribution analysis in Fig. 2c, we focused on genes carrying only one target variant in a given GTEx individual and calculated

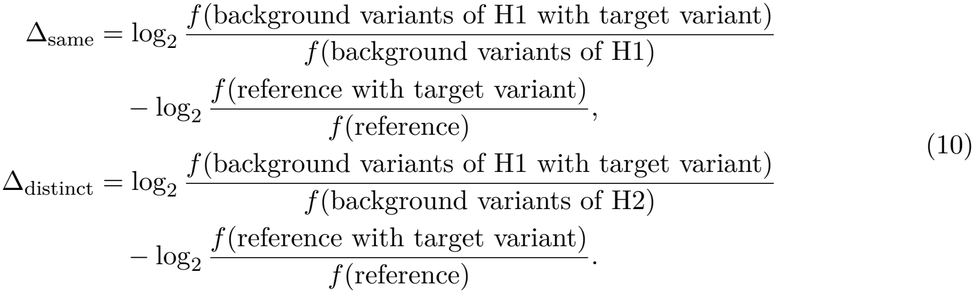

Here, *f* denotes predicted gene expression. H1 denotes the haplotype carrying the target variant, and H2 denotes the other haplotype; background variants exclude the target variant.

For the evaluation of model selectivity for regulatory variants in Fig. 2d, we further restricted the analysis to genes carrying one target variant and at least one eligible control variant in the same individual. This subset comprised 485 GTEx gene–sample observations spanning 271 genes and 40 individuals. For each target variant, we selected controls from the other heterozygous SNVs carried by the same individual. Controls had to lie outside the gene–tissue fine-mapped credible sets, within all three models’ input windows and on the same side of the TSS as the target. We matched controls by distance to the TSS: when the target was within 5 kb of the TSS, the distance difference could not exceed 1 kb; otherwise, it could not exceed 20% of the target’s distance. We also matched controls by minor allele frequency, requiring a difference of no more than 0.05. Eligible controls were ranked first by distance difference and then by allele-frequency difference, retaining up to five controls per target. For the comparison with individual matched control variants, we calculated the ratio of the target’s predicted effect magnitude to the median effect magnitude of its matched controls (*R*_control_). For the comparison with combined background variants, we calculated the ratio of the target’s predicted effect magnitude to the combined effect magnitude of background variants on the same haplotype (*R*_background_).

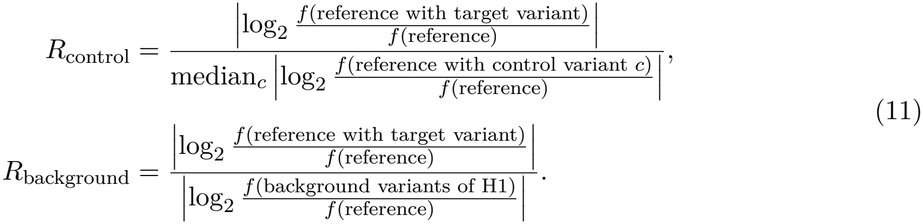

Here, *c* indexes matched control variants, and H1 denotes the target-bearing haplotype with the target variant removed. Using the same gene set as Fig. 2d, we calculated Pearson correlations between predicted and measured haplotype expression contrasts for target-only, background-only and full personal sequences, separately for LR and SR measurements (Fig. 2f), without the gene–tissue centering used in Fig. 1b,c. Confidence intervals were calculated from 2,000 gene-bootstrap resamples, retaining all observations per sampled gene and using the same resamples across the three prediction configurations.

## Supplementary information

**Figure S1:**
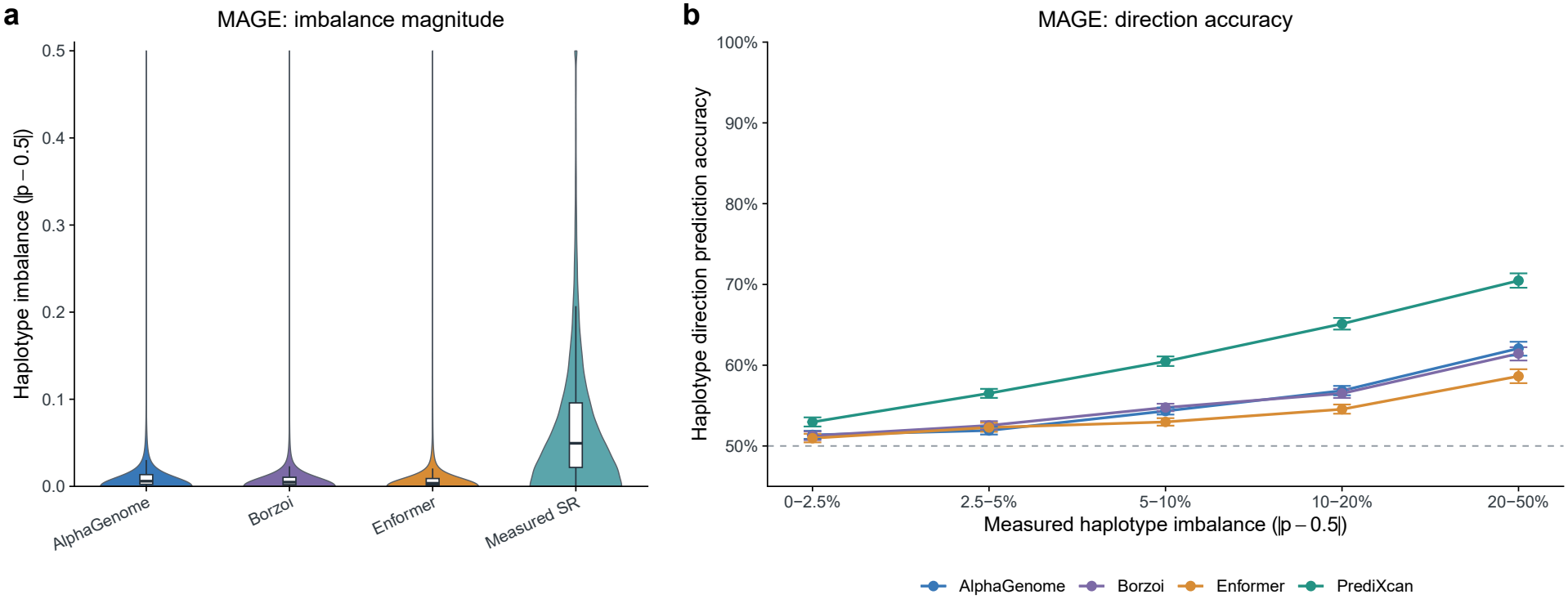
Haplotype imbalance magnitude and direction prediction in MAGE. (a) Distributions of predicted and measured haplotype imbalance in MAGE, defined as| *p−* 0.5 |, where *p* is the proportion of expression from one haplotype. Boxes show medians and interquartile ranges, with 1.5-IQR whiskers. (b) Accuracy in predicting which haplotype has higher expression, stratified by measured haplotype imbalance in MAGE SR data. Error bars indicate 95% percentile confidence intervals from 2,000 donor-bootstrap resamples, retaining all observations from each sampled donor; the dashed line marks 50% accuracy.

## Notes

### Competing Interest Statement

The authors have declared no competing interest.

